# Application of modern shallow-learning and tabular foundation models for the prediction of bacterial phenotypes

**DOI:** 10.64898/2026.12.23.776492

**Authors:** Alessio Masoni, Marco Galardini

## Abstract

Machine learning (ML) is applied to bacterial genomes for two purposes: predicting the phenotypes of unseen isolates and identifying the genetic variants that may cause them. Bacterial datasets violate standard ML assumptions, because isolates share a strong population structure and variants far outnumber samples. It is also largely untested whether modern tabular models recover true causal loci. Here we present bac-nortia, a command-line tool that trains gradient-boosted decision trees (CatBoost, XGBoost, LightGBM), a deep tabular model (TabNet) and tabular foundation models (TabPFN, TabICL) on bacterial genomic data. The tool filters and clusters variants, splits data by population clusters, and ranks features by their importance. On 15 curated datasets from ten species, the bac-nortia gradient-boosted and tabular foundation models outperformed existing microbial ML tools, with CatBoost being the strongest model on both binary and continuous phenotypes, although population structure still influenced training. Using gene embeddings from a genome language model as input, instead of binary k-mer matrices, greatly reduced the number of features and gave comparable accuracy on most datasets. Finally, we used feature importance to test whether the models recover experimentally validated causal loci, and compared them with existing ML tools and a linear mixed model genome-wide association study (GWAS) method, showing how ML models are equally capable at recovering causal variants as a single-variant GWAS. bac-nortia provides a unified pipeline to apply state-of-the-art ML models to bacterial genomics datasets.

## Background

The rapid expansion of genomic sequencing applied to bacterial species has made it possible to apply statistical genetics and machine learning (ML) methods to collections of genomes and phenotypes^1^. Machine learning applications on genomic datasets have, generally speaking, two objectives: predicting the phenotype of a yet-unseen sample from its genomic content, and using the relative weight of each input variant in the trained model as a proxy for the association of the variant with the phenotype. The latter objective can therefore also be used to identify potential causal variants, meaning that a mechanistic model of how the variant effect results in changes in phenotype can be hypothesized and tested experimentally.

As with other applications of ML outside of biological systems, explicit and latent biases in the training data can result in a model that achieves a high predictive performance in the training set, but a much poorer one on out-of-distribution unseen samples (overfitting). This problem is especially acute in biological systems, which are ultimately all related through a shared evolutionary history, and therefore not truly independent, a common assumption for ML models. Microbial datasets are even more affected by this problem because of the strong population structure induced by the lack of chromosomal recombination as the main reproduction mechanism^2^. Microbial datasets whose held-out test overlaps in terms of population structure with the training set will then show an inflated prediction performance, and will tend to give a higher weight to the genetic determinants defining each clade rather than the variants that are causal for the phenotype^3^.

Despite the recent successes of deep-learning and transformer based models applied to biological sequence datasets, advanced shallow ML models such as gradient-boosted trees continue to achieve the highest performance with tabular datasets^4^; genetic variation encoded as binary presence absence matrices is in fact one example of a tabular data structure. These models also have the advantage of being computationally efficient and interpretable, thus making it comparatively simple to identify candidate causal variants. Several software packages applying shallow ML models to bacterial genomic datasets have been reported, including employing random forest^5–7^, linear and logistic regression^8,9^, and gradient-boosted trees^10–12^, although each tool usually offers a single model.

Tabular foundation models (TFMs) are at the interface between tabular learning and advanced ML approaches^13^. In order to avoid the limitations of training on a single dataset, which results in a poorer performance against shallow models, TFMs use a two-dimensional transformer architecture pre-trained on a large synthetic tabular dataset, and perform training and inference via a single forward pass through the model, without updating the weights^14^. When applied to relatively large datasets (between 100 and 100,000 samples) with relatively few features (between a few tens and a few thousand), TFMs have been shown to perform on par or better than shallow models^14,15^. How these models perform on bacterial genomic datasets has however not been tested yet.

Given that genetic variants are either present or absent in a sample, they are best encoded as binary matrices, which simplifies data processing while leading to a much larger number of features than samples (p >> n)^16^, which limits the ability of ML models to achieve a high predictive performance and identifying putative causal variants^17^. Clustering variants with correlated presence/absence vectors across samples and gene burden tests are two methods commonly used to tackle this problem. More recently, genome language models (gLMs) have been proposed and trained specifically for bacteria^18,19^, allowing for input genomes to be transposed into a continuous multi-dimensional representation commonly termed embeddings. Whether this representation of genetic variation can be used as input for ML models, and especially how it performs compared to the classic binary variant representation has not been explored to date.

Here we present bac-nortia, a command-line tool that implements the best practices in variant filtering, training, validation, and test partitioning, and offering the state of the art shallow and tabular learning models, including TFMs. We specifically focus on testing bacnortia on curated datasets with known causal variants in order to not only evaluate prediction performance, but also the ability of modern ML models to identify the genetic determinants of bacterial phenotypes.

## Results

### bac-nortia provides access to state of the art tabular learning for microbial datasets

We have written the bac-nortia command line tool in order to provide microbiology researchers with access to the state of the art models for tabular learning, and combine it with the best practices that are specific to machine learning applied to microbial genomics datasets (**Figure 1**). We allow for four input formats covering the majority of variant types and tool outputs: 1) VCF format for short variants called against a reference, 2) genomic coordinates for gene burden testing, 3) tab- or space-delimited format for encoding presence/absence patterns (genes, k-mers, and structural variants), and 4) gene cluster specific k-mers^20^. bac-nortia uses two mechanisms to reduce the number of variants used for model training; 1) an allele frequency filter, and 2) a correlation based filter, in which variants with correlated presence absence patterns are grouped together. The resulting genetic variants can be used to train six machine learning models, divided into three categories: three models are based on gradient boosted trees (CatBoost^21^, XGBoost^22^, and LightGBM^23^), one is classified as deep-learning (TabNet^24^), and two as TFMs (TabPFN^13^ and TabICL^25,26^). Gradient boosted tree models are trained by adding shallow decision trees at each optimization cycle, so that each one corrects the errors of the preceding trees, tabular deep learning models apply iterative gradient-based optimization at training time, while tabular foundation models are pretrained transformers, performing predictions using the given training rows as context.

**Figure 1.**
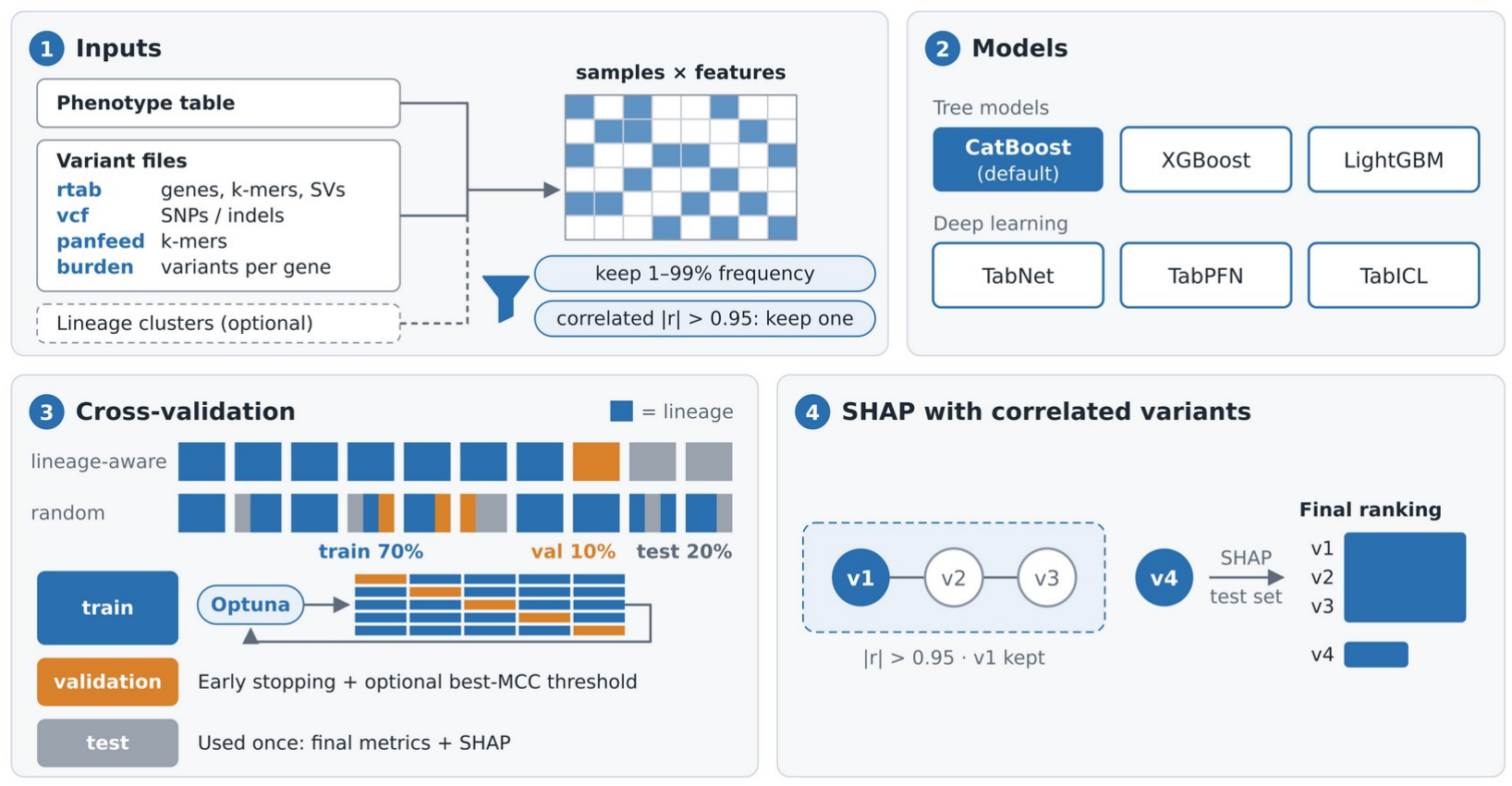
Schematic representation of the bac-nortia pipeline.

Regardless of the algorithm chosen, the training follows the same best practice strategy of dividing the training data into train, validation and test sets, with the option to do a lineage-aware splitting, thus addressing the one main source of overfitting in microbial datasets^3^. For binary targets, the pipeline optionally performs stratified splitting to preserve class proportions. After model training, bac-nortia further provides a feature importance analysis using SHAP values^27^, computed with TreeSHAP^28^ for the gradient boosted tree models, and approximated with a model-agnostic Kernel SHAP method^27^ for the deep-learning and TFMs. In order to improve the annotation of important features, bac-nortia links the filtered variants used for training to the set of correlated variants.

We tested bac-nortia on a set of 15 publicly available bacterial genomics datasets^29–43^ (**Figure 2A, Supplementary Table 1**), spanning ten species and a mixture of binary and continuous phenotypes, which we chose for the presence of experimentally validated causal variants. We compared the models offered by bac-nortia against the ElasticNet approach implemented in pyseer^9^, Kover CART^44^ (decision tree based algorithm), and PhenotypeSeeker^8^ (regularized regression model, **Figure 2B, 2C**, and **Supplementary Table S2**). CatBoost achieved the highest performance, with a median test MCC of 0.52 across studies on binary phenotypes, against 0.45 for Kover CART, 0.40 for pyseer and 0.19 for PhenotypeSeeker. On continuous phenotypes CatBoost again performed best (median test R^2^ 0.35, against 0.10 for pyseer and 0.20 for PhenotypeSeeker), although performance varied widely between studies for all methods. Across the six bac-nortia models we observed a similar performance profile within the same datasets, with TabNet underperforming compared with the other models (**Supplementary Figure S1**). As expected, we observed a similar performance degradation from training to validation and test sets for a representative model of each category (gradient boosted trees, TFMs, and ElasticNet), with the biggest drop restricted to three binary datasets (**Supplementary Figure S1**): The largest drops from training to test were for the targets clinical origin in *C. jejuni*^30^ (study 1, MCC 0.70 → 0.00), invasiveness in *E. coli* urosepsis^40^ (study 4, 0.73 → 0.02) and phage resistance in *S. aureus*^33^ (study 11, 0.74 → 0.12), in those cases predictive performance on the training genomes did not hold in the unseen test genomes. We further investigated the source of the large variability in the test dataset predictive performance, focusing on datasets with binary phenotypes and trained using CatBoost; we found a relatively strong (*r* = 0.65, p-value = 0.012; **Figure 2C**) correlation between the phenotype variance between lineages, indicating the degree to which a phenotype class is following population structure clusters and prediction performance on the test set. This suggests that despite the use of a population aware training strategy, classical machine learning might still rely on genetic variants that identify the lineage. The correlation was positive for all models and tools (Spearman ρ between 0.34 and 0.76), although significant (p < 0.05) only for CatBoost, LightGBM and TabNet among the bac-nortia models (**Supplementary Figure S2**).

**Figure 2.**
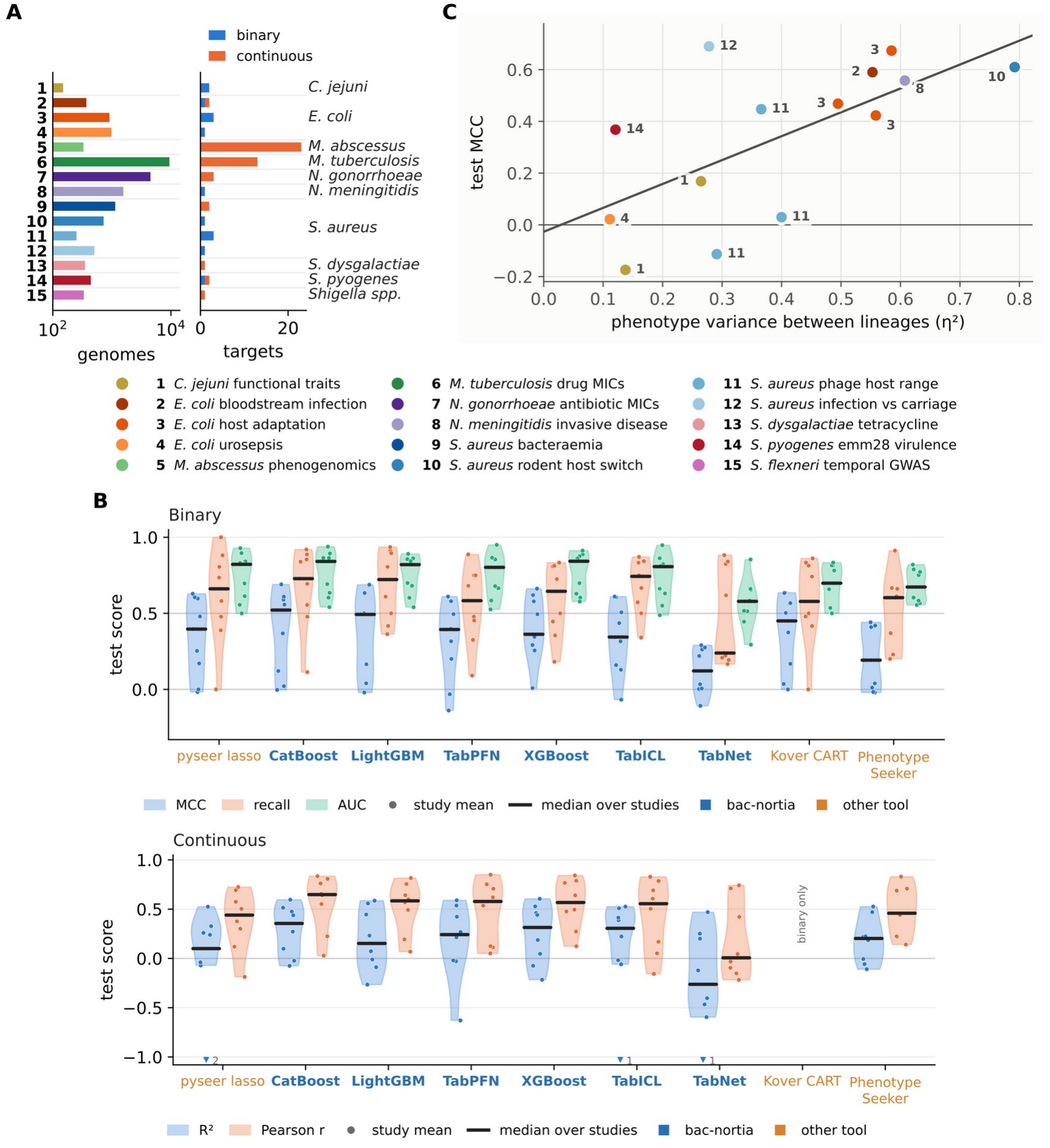
Evaluation of bac-nortia on curated microbial datasets. A) Overview of the bacterial genomics datasets used for evaluating bac-nortia, indicating the number of genomes (left panel) and number and type of target phenotypes for each study (right panel). B) Test set performance for the datasets with binary (top panel) and continuous (bottom panel) phenotypes; each dot is the mean of one study. Kover CART has no values for continuous phenotypes as it only supports binary ones. C) Correlation between phenotype variance between lineages and Matthews correlation coefficient (MCC) on the test set for the datasets with binary phenotypes trained using CatBoost. The solid diagonal line indicates the linear regression fit.

As bac-nortia allows for multiple variant types to be used as input, we compared the predictive performance of each model using gene cluster k-mers, SNPs called against a reference, and a SNPs matrix plus a pangenome-wide gene presence/absence matrix (**Supplementary Figure S3** and **Supplementary Table S3**). Overall using SNPs alone generally degraded predictive performance, while combining them with gene presence/absence patterns led to a performance recovery to the level of gene-cluster k-mers. For binary phenotypes, the k-mer input achieved the highest median MCC values for CatBoost (0.423) and LightGBM (0.337), the SNPs-only input had generally the lowest performance with the exception of TabPFN (0.342), and the combined SNPs plus gene presence/absence matrix performed the best for XGBoost (0.478), TabNet (0.172), and TabICL (0.358). For the continuous phenotypes, the k-mer input generally led to the highest median R^2^ values across models (CatBoost 0.015, XGBoost 0.063, LightGBM 0.024, TabPFN 0.006, and TabICL 0.010), with the exception of TabNet, for which the combined SNPs and gene presence/absence matrix input achieved the highest R^2^ value (−0.074). Differences on continuous targets across input types were more pronounced when considering the median Pearson’s *r*; k-mers inputs performed best for the gradient-boosted tree models (CatBoost 0.33, XGBoost 0.37, LightGBM 0.39), SNPs plus gene presence/absence performed best for TabNet (0.20), and SNPs alone achieved the highest median *r* value for the TFMs (TabPFN 0.31 and TabICL 0.37).

### Gene-level embeddings achieve comparable predictive performance to traditional variants

Given the availability and ease of use of bacterial gLMs^18,19^, we provided bac-nortia with the ability to load a tab-delimited file with continuous values derived from gLMs’ embeddings instead of binary presence/absence patterns of individual variants. We evaluated this novel way to represent genetic variation by comparing a CatBoost model trained on k-mer presence/absence patterns against the contextual gene embeddings generated by bacformer^18^ (**Figure 3A**). We observed an expected stark reduction in the number of features, as bacformer generates a single embedding vector for each gene, while k-mers necessarily cannot, although they also capture synonymous and non-coding variants. We then evaluated the predictive performance of a CatBoost model trained on the curated 15 datasets, and observed a substantial correlation between the models trained on k-mers versus bacformer embeddings, with an r-value of 0.69 (p-value = 0.006) and 0.67 (p-value = 6×10^−7^) for binary and continuous phenotypes, respectively (**Figure 3B**). A notable exception was the continuous *Mycobacterium tubercolosis* minimum inhibitory concentration (MIC) dataset^32^, for which a CatBoost model trained on bacformer embeddings (0.079/0.071 R^2^ mean/median) systematically underperformed k-mers (0.438/0.499 R^2^ mean/median, **Figure 3B**), suggesting that the genomic embeddings obtained by mean pooling the vectors generated by bacformer do not fully capture the signal from short variants, which outnumber gene presence/absence variants in species with a closed pangenome such as *M. tuberculosis*. A TabPFN model trained on the same inputs showed a similar correlation between k-mers and bacformer embeddings, with an *r*-value of 0.72 (p-value = 0.004) and 0.51 (p-value = 4×10^−4^) for binary and continuous phenotypes, respectively, and the same performance gap for the *M. tuberculosis* MIC dataset^32^ (0.114/0.118 versus 0.423/0.474 R^2^ mean/median, **Supplementary Figure S4**). This suggests that the choice of classifier/regressor is not the source of the differences we observed between the two variant encodings.

**Figure 3.**
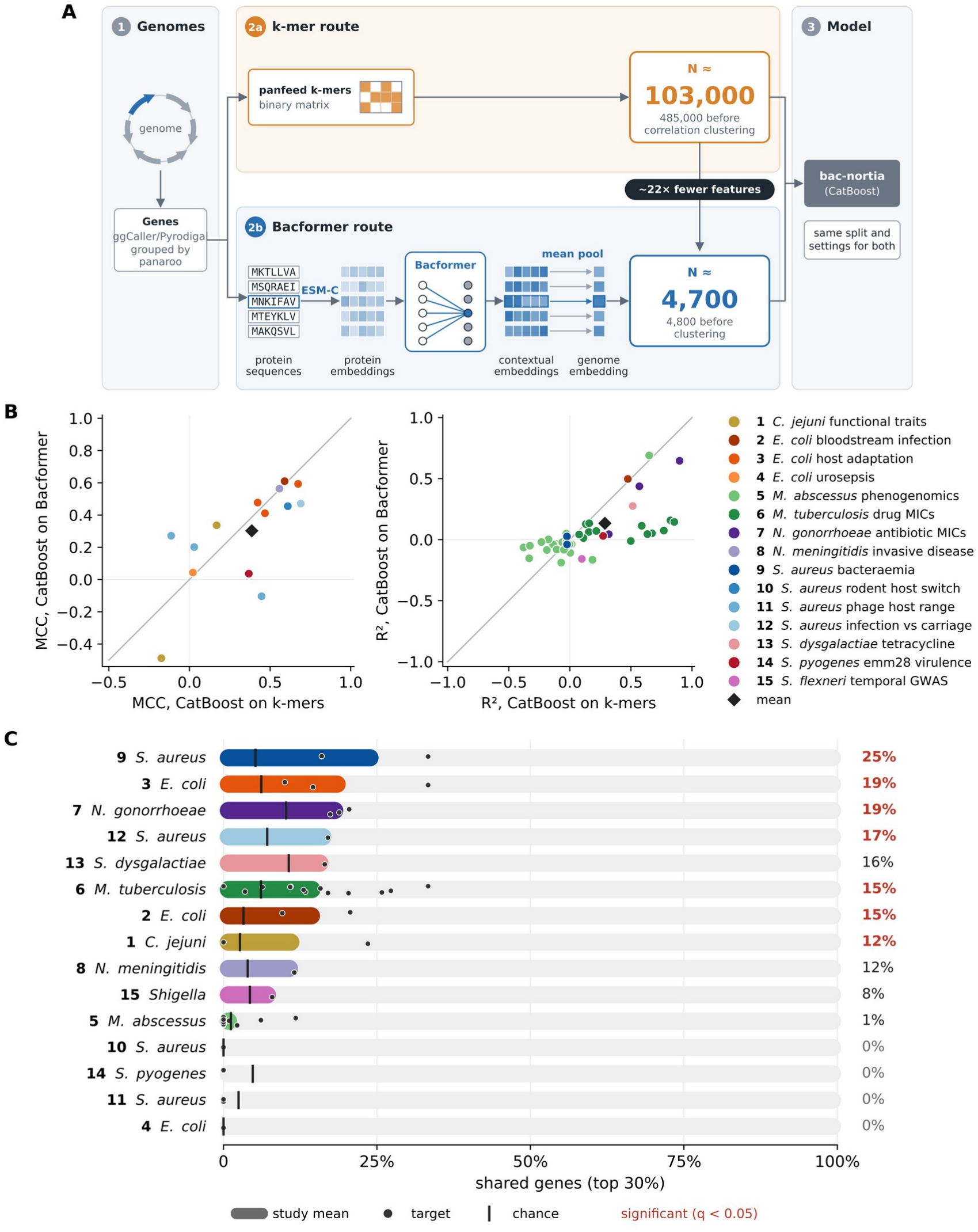
Comparison of traditional k-mer variants against contextual gene embeddings. A) Scheme of the comparison between models trained on k-mer presence/absence patterns versus contextual mean-pooled gene embeddings. The number of features is the approximate average across all tested studies. B) Test set prediction performance for CatBoost models trained on k-mer presence/absence patterns and contextual gene embeddings. C) The fraction of top 30% of genes by mean |SHAP| which is shared between the 2 models (each dot is a target, the bar is the study mean, the black vertical line indicates the permuted null expectation). The study mean is printed in red for the seven studies whose overlap is significantly larger than the permuted null (Benjamini-Hochberg q-value < 0.05).

We next asked whether the same model trained with the two input types would select similar features as highly informative for the prediction task. To make this comparison possible we mapped each k-mer to its gene cluster, and then measured the level of overlap in gene clusters in the top 30% of features ranked by their SHAP value, and compared it with the overlap that would be expected by chance (**Figure 3C**). The top genes from the two variant encodings overlapped more than expected by chance (on average 10.6% shared per study, versus 4.5%). This overlap increase was significant in seven of the 15 studies (permutation test with 2,000 shuffles, Benjamini-Hochberg q-value < 0.05), suggesting that, despite the different variant encodings, predictions rely on the same genetic signal.

### Recovery of known causal variants is consistent across the top performing models

One of the objectives of machine learning applied to biological datasets is the understanding of the mechanisms behind phenotypic variation, and it is usually achieved through a feature importance analysis such as that enabled by SHAP values. Leveraging our curated set of bacterial datasets for which at least one causal variant was validated (**Figure 2A** and **Supplementary Table S1**) we asked which model was able to recover these variants by ranking them in the top 30% of features by absolute SHAP value; failing that, we looked at the feature with the highest presence/absence vector Pearson correlation with that of the causal variant (**Figure 4A**). On average, the bac-nortia models recovered the causal variants in 5.8 of the 12 studies whose causal loci matched a pangenome gene cluster, compared with 1.3 for pyseer, Kover CART and PhenotypeSeeker. Among the bac-nortia models, TabNet recovered the most loci (15 loci across 6 studies, **Figure 4B**); all tools, with the exception of PhenotypeSeeker, directly recovered the HPI causal locus from study 2 (*E. coli* bloodstream infection^38^), and most models and tools also recovered the *rpoB* S450L SNP from study 6 (*M. tuberculosis*^32^), while the *rplD* G70D SNP from study 7 (*N. gonorrhoeae*^34^) was recovered by CatBoost, LightGBM, and XGBoost. To investigate whether the relatively limited recovery of known causal variants was specific to ML models, we performed a genome-wide association study (GWAS) using the linear mixed model (LMM) implemented in pyseer^45^. The LMM recovered 12 loci across six of the 12 studies, comparable to the average 5.8 studies for the bac-nortia models (**Figure 4B**); interestingly, the set of recovered loci was identical to that recovered by LightGBM. We next asked whether using a different variant set such as SNPs and gene presence/absence patterns would lead to a higher recall of causal variants (**Supplementary Figure 7**); using gene cluster k-mers led to the highest number of recovered loci across the bac-nortia models (average 11.7 out of 45), while SNPs alone led to an average of 3.5 loci recovered across models, which increased to 5.7 when including gene presence/absence patterns.

**Figure 4.**
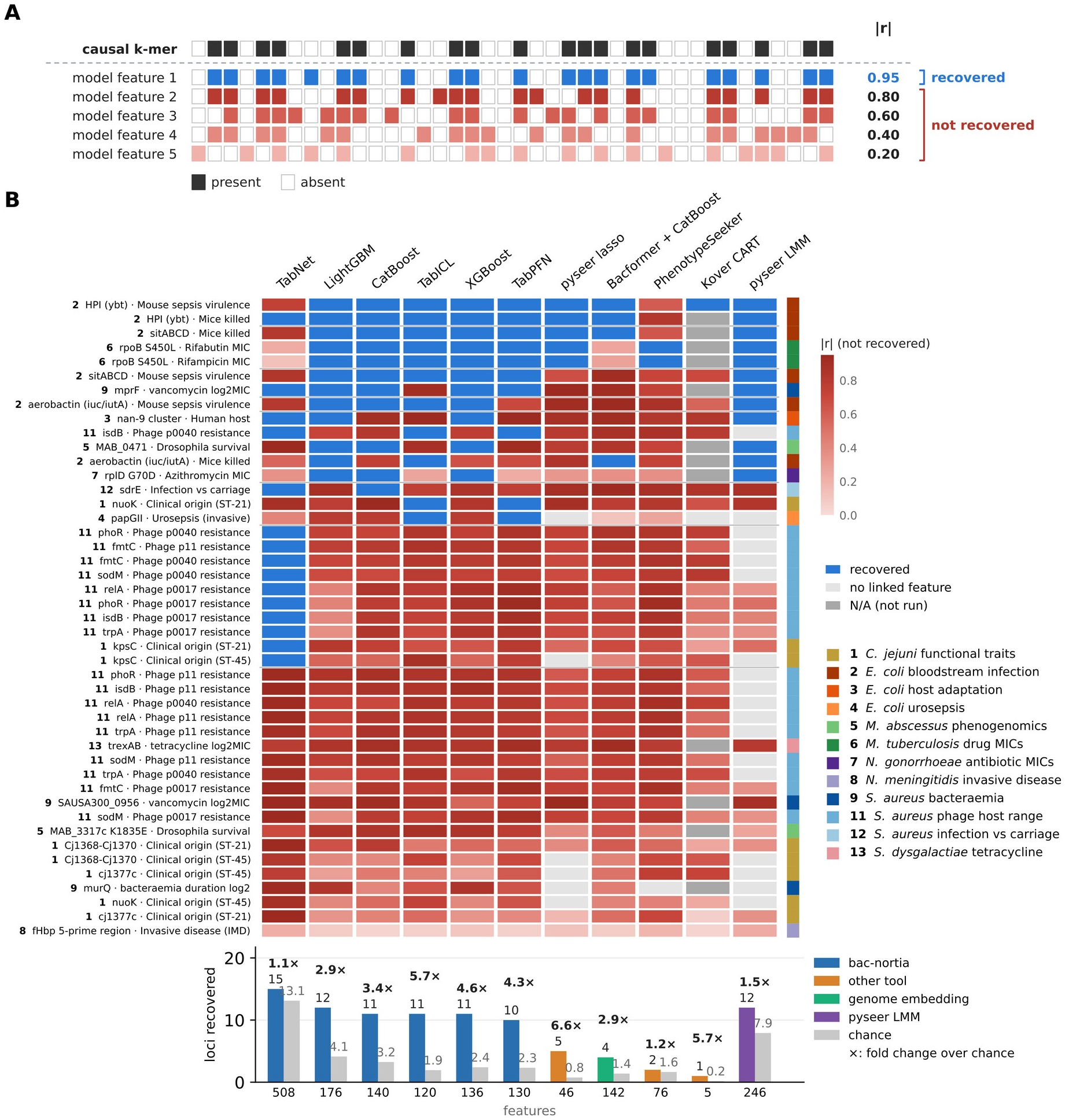
Recovery of causal variants across models and studies. A) Schematic of the assessment on the recovery of known genetic variants. B) Direct recovery of known variants (blue squares) and highest absolute Pearson correlation found for models/study pairs with no direct recovery (red squares). White squares indicate that the model selected no feature with absolute SHAP value greater than zero, and grey squares loci for which the model or tool was not run (e.g. Kover CART only supports binary phenotypes); the palest red squares indicate an absolute Pearson correlation close to zero. The barplot at the bottom of the heatmap indicates the degree of enrichment against random chance for the number of directly recovered variants. pyseer LMM refers to a single variant GWAS analysis and not to a ML model.

The number of recovered loci is dependent on the number of features with non-zero SHAP values; we therefore compared the ability of each model and tool to recover causal variants with that of a model that selects the same number of random features. All models and tools recovered a larger number of causal loci than could be expected by chance, with pyseer with lasso regularization achieving the largest enrichment (fold change of 6.6), due to the smaller set of features that this tool selects (**Figure 4B**). Among the bac-nortia models, TabNet achieved the smallest enrichment of causal variants over random chance (fold change of 1.1) even though it recovered the highest absolute number of causal loci, which is due to the higher number of features with non-zero SHAP values it selects during training. For the causal variants that were not recovered, the feature most correlated with the causal variant among each model’s top-ranked features reached similar absolute Pearson correlation values across models and tools (median 0.57–0.89), suggesting that models with different architectures may assign importance to the same presence/absence patterns even when the feature carrying them is not the causal variant itself. We tested this by comparing the top 30% SHAP features of each pair of bac-nortia models, matching each feature to its most correlated counterpart in the other model (**Supplementary Figure S5**). The average was 0.57 across all pairwise model comparisons, 0.64 for gradient-boosted trees models, and 0.64 for TFMs. The highest correlation was 0.84, between TabPFN and TabICL.

Given that k-mer features can be mapped back to a reference genome, we also explored the possibility of using the absolute SHAP values to build visualizations that are equivalent to Manhattan plots in GWAS studies (**Figure 5** and **Supplementary Figure S7**). Across studies, types of causal variants (SNPs versus gene presence/absence) and model types, we observed that both bac-nortia (CatBoost and TabICL) and pyseer could highlight the k-mers spanning the SNP causal for the high rifampicin MIC in *M. tubercolosis*^32^, while surrounding k-mers had either zero or low absolute SHAP (**Figure 5**). For gene presence/absence variants, both CatBoost and pyseer assigned high absolute SHAP values to k-mers across the whole *E. coli* HPI locus^38^ (study 2), while other loci such as *mprF, sdrE* and aerobactin were highlighted only weakly or by a single model (**Figure 5** and **Supplementary Figure S7**). In other cases the plots gave little or no indication of the causal locus, for two different reasons: For *rplD* G70D (study 7^34^) the k-mers spanning the variant received low absolute SHAP values. For MAB_0471 (study 5^43^), *kpsC* (study 1^30^) and *isdB* (study 11^33^) the k-mers at the locus were retained in the panfeed filtered matrix but all received a SHAP value of zero, and the signal was taken up instead by k-mers aligned elsewhere in the genome. For MAB_0471 this was a k-mer of the panaroo group_17658, used by CatBoost, XGBoost and LightGBM.

**Figure 5.**
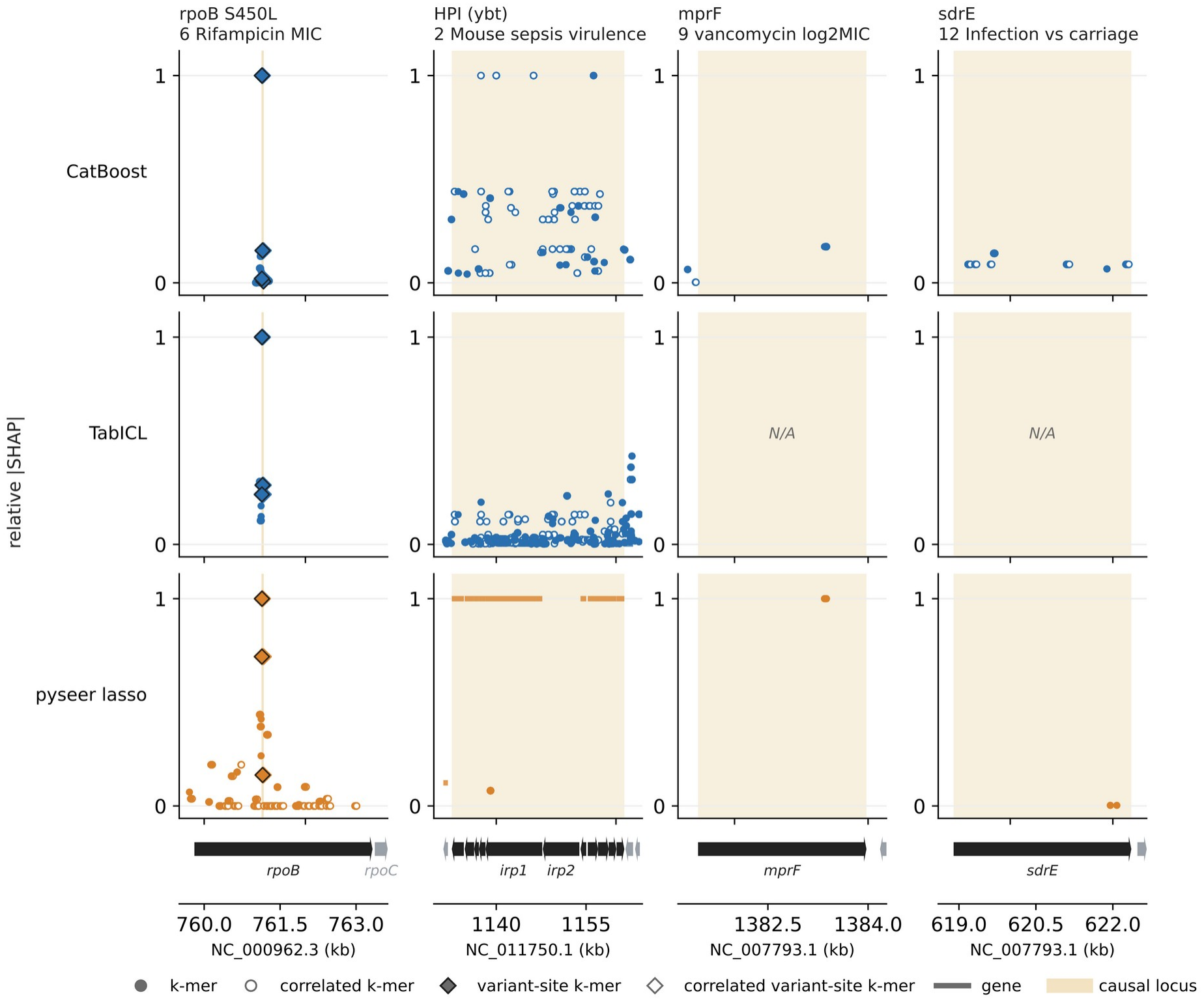
Visualization of SHAP values against genomic coordinates. Examples for four studies across three models. N/A indicates that no features with absolute SHAP value greater than zero were found in that region.

## Discussion

Machine learning applied to bacterial genomics datasets has to potential to reap the rewards of accumulating genomic sequences together with their associated phenotypes. These methods can serve the dual purpose of predicting the phenotype from the genome sequence of a new sample and to use the training data and the model weights to identify putative causal variants. While predictive performance on bacterial phenotypes has been studied at length^46,47^, to our knowledge this is the first study to focus on the recovery of causal variants, which we could formally measure thanks to our curated list of 15 studies.

Perhaps more so than with other genomic datasets, microbial populations are characterized by a population structure bias that affects one of the core assumptions in ML; that is, sample independence. Ignoring this fundamental problem has been shown to result in inflated prediction performances^3^, and likely in the models relying on the genetic determinants that define the population structure itself rather than those that are directly related to the phenotype of interest. In addition, genomic datasets applied to ML often result in a significantly larger number of features (i.e. genetic variants) than of samples, which significantly affect model training and therefore both predictions and feature importance analysis^16^. With these two broad limitations in mind, we designed bac-nortia to include feature pre-processing and population structure aware splitting of training data, so that these common pitfalls can be avoided from users of this tool. We also have included TFMs, which have been shown to work best when the number of samples is in the 10^2^ to the 10^5^ range; to the best of our knowledge TFMs had not been previously applied to bacterial data.

When measuring prediction performance across binary and continuous phenotypes, we confirmed that gradient boosted trees outperform other model types using tabular data. We note however that the TabPFN TFM achieved higher predictive performance than CatBoost (the overall best gradient boosted tree model) in four of the eight studies with continuous phenotypes, even though these studies had a median sample size of 353, which is in the lower end of the optimal size for these models. Both TFMs models achieved a better performance over the tabular deep-learning approach implemented in TabNet, which again confirms that what can now be classified as “classical” deep learning is not appropriate for tabular learning in bacterial datasets.

Genome language models have recently been introduced, with at least two implementations specifically targeted at bacterial datasets^18,19^. One of their features is the ability to transpose biological sequences, whose variation has virtually always been encoded as binary vectors, into a fixed multi-dimensional continuous space. We therefore introduced the possibility of using these continuous value embeddings as input for the models in bac-nortia. Using the gene-level embeddings produced by bacformer, we have shown how predictions and feature importance are essentially comparable with the use of a binary k-mer presence/absence matrix. One notable exception was the performance on the *M. tuberculosis* study^32^, in which gene embeddings underperformed k-mers; we propose that the closed pangenome^48^ of this species implies that causal variants are predominantly due to short variants, which might not be efficiently captured by averaging (mean-pooling) the embeddings across all dimensions for each gene. This limitation could however be overcome by new gLMs, a different processing of gene embeddings, or combining variant presence/absence patterns with embeddings as part of the same training set.

Thanks to our curated dataset, we could explicitly test whether ML models could recover known causal variants through a feature importance analysis, which we have argued is the other main use of ML on biological datasets. Even though the models implemented in bacnortia could directly recover the causal locus in an average of 5.8 studies over 12, this number is on par with what we found when running a single-variant GWAS analysis on the same input dataset (six studies), which is a more direct method to identify putative causal variants. This suggests that the inability to directly identify causal variants for the other studies is not due to the choice of ML model. Compared to a GWAS-based approach, the ML models are able to still identify variants with a relatively high correlation with the causative variant, some of which could conceivably be untested true causal variants. We also observed that encoding genetic variation as k-mers led to a higher recall than using short variants alone or in combination with gene presence/absence patterns.

## Conclusions

With this work, we have implemented the fields’ best practices in training tabular learners on bacterial genetic datasets, as well as offering for the first time the possibility to train TFMs models and use gLMs embeddings as inputs. We can anticipate that future work should be focused on identifying strategies to further reduce the bias induced by population structure, as well as expanding the number of genomic studies used to formally test the ability of ML models to elucidate the mechanism linking genetic to phenotypic variation.

## Methods

### Development of bac-nortia

bac-nortia (version 0.2.1) is a command-line tool and library written in the Python programming language. It was developed and tested using the following libraries and versions: numpy 2.5.2^49^, scipy 1.18.0^50^, pandas 3.0.5^51^ and scikit-learn 1.9.0^52^ for data handling, model selection and evaluation. The gradient boosted tree models are built on catboost 1.2.10^21^, xgboost 3.4.1^22^ and lightgbm 4.7.0^23^. The tabular foundation models are built on pytorch-tabnet 4.1.0^24^, tabpfn 10.3.0 (TabPFN v3.5 weights)^13^ and tabicl 2.2.1^25,26^, all of which run on torch 2.13.0. The hyperparameter search uses optuna 4.9.0^53^, and the feature importance analysis uses shap 0.52.0^27,28^. The package also depends on numba 0.67.0^54^, pysam 0.24.0, biopython 1.88^55^ and matplotlib 3.11.1^56^.

A variety of large language models and agentic harnesses were used throughout the development of the package, including for developing the unit and continuous integration tests, and for reviewing the code. The authors have also manually reviewed and edited the code and have run tests with real datasets to identify bugs and improve the software’s usability.

### Collection of bacterial datasets with validated causal variants

We collected 15 bacterial genomics studies with at least one experimentally validated causal variant to test the ability of bac-nortia models and competing software to identify them through feature importance analysis. We first identified 15 potential studies through a literature search automated through Google Scholar Labs and had four coding agents expand the list and populate a metadata file following an example table with two manually parsed studies. The resulting datasets were further curated manually, resulting in the 15 studies listed in **Supplementary Table S1**. Genomes and phenotypes were collected for each study from the accessions and supplementary tables of the source publications. Raw reads were assembled with SKESA 3.0.0^57^, and the genomes were processed with the microGWAS pipeline^58^. Genes were called and annotated with ggCaller 1.5.2^59^, except for study 6^32^, where we used pyrodigal 3.7.1^60,61^ because of the large number of genomes. Gene clusters were then built with panaroo 1.8.0^62^ (with the “--clean-mode strict” argument). For each gene cluster, panfeed 1.8.0^20^ extracted k-mers together with 250 bp upstream and 100 bp downstream of the coding sequence. Pairwise sample distances were computed from mash 2.3^63^ sketches of 10,000 hashes, and sequence types were called with mlst 2.16.4.

### Prediction performance comparisons

All models and tools were trained and tested on the same data splits. For each study, population structure clusters were obtained using the multi-locus sequence types called by mlst or the lineages published with the study. bac-nortia split each target into training (70%), validation (10%) and test (20%) sets. Each population structure cluster was kept entirely within one set, and binary targets were stratified in each class. Variants present in fewer than 3% or more than 97% of the genomes were removed. Variants whose presence/absence patterns correlated above 0.95 Pearson’s correlation in the training genomes were collapsed to a single representative. Hyperparameters were tuned with Optuna (50 trials, 5-fold cross-validation). TabPFN and TabICL needed separate treatment, since their transformers architecture uses all features at once, meaning that compute grows quadratically with the number of features, thus making training on the full set of filtered genetic variants computationally impractical. Both models were trained on a subset of the filtered matrix selected by mutual information, and the subset was reselected within every cross-validation fold. The subset size was tuned in the same 50 Optuna trials as the other models: 50–200 features for TabPFN and 50–500 for TabICL.

pyseer 1.4.2^9^ and Kover 2.0.7^44^ were given the same filtered matrix and training genomes as bac-nortia. pyseer was run as a lasso classifier or regressor with sequence reweighting and the study’s population structure clusters (arguments “--wg enet --alpha 1 --sequence-reweighting --lineage-clusters”), with its own frequency and correlation filters disabled.

Kover, which supports binary phenotypes only, learned a decision tree (“kover learn tree --hp-choice cv --folds 5 --max-depth 20”). The weight of its minority class was chosen by cross-validation between 1 and the class ratio. PhenotypeSeeker 1.2.3^8^ counts its own 13-mers from the assemblies. It was run on the same training genomes with Gerstein-Sonnhammer-Chothia weights and the same frequency bounds as bac-nortia, without Bonferroni correction, keeping at most 1,000 k-mers.

All models were scored on the same held-out test set. Binary targets were scored with the Matthews correlation coefficient (MCC) and continuous targets with the coefficient of determination (R^2^). For binary targets, the decision threshold was the one that maximised MCC on the validation set. To measure how much of the phenotype variance lies between population structure clusters, we computed η^2^ from a one-way ANOVA of the phenotype over clusters with at least two genomes. We then correlated it with the test score using Pearson and Spearman correlation.

### Generation of gene embeddings

We translated the gene calls of the ggCaller or Pyrodigal GFF and embedded each protein with ESM-C small^64^ (Synthyra/ESMplusplus_small, revision 46c5f7d, 960 dimensions), averaging the embeddings of its residues. For each genome, we ordered the protein embeddings by contig, longest contig first, and then by start position and passed them to Bacformer^18^ (bacformer 0.2.0, checkpoint macwiatrak/bacformer-large-masked-MAG) up to 9,000 proteins and 1,000 contigs per genome. Bacformer returns one contextual embedding per protein. We averaged these over the members of each gene cluster, then over the embedding dimension, giving one value per gene cluster per genome. We removed gene clusters below the allele frequency threshold and set absent genes to a value of zero.

For each target, we compared the k-mer and embedding scores with Pearson correlation. To compare the features each model relies on, we mapped each k-mer to its gene cluster and took the gene clusters in the top 30% of features by mean absolute SHAP value. We tested the overlap between the two sets against a null distribution from 2,000 shuffles of the ranked lists per target, and corrected the per-study p-values across the 15 studies using the Benjamini-Hochberg correction.

### Recovery of validated causal variants

For each validated causal variant we derived the presence/absence pattern of the causal allele across the training genomes, using the locus tags and aliases reported in the source publication. Studies whose locus had no matching gene cluster in the pangenome could not be scored and were excluded (**Supplementary Table S1**). pyseer^45^ was also run as a single-variant GWAS rather than the predictive model, using the linear mixed model. Its input was the full panfeed pattern table, before bac-nortia’s frequency and correlation filters, with the phenotypes and kinship matrix prepared by microGWAS. Patterns below the association p-value threshold were considered as recovered.

Every feature ranked by a model was then compared with this pattern through the absolute Pearson correlation over the same genomes. A locus counts as recovered when a feature in the top 30% of the model’s features with a non-zero SHAP value correlates above 0.95 with the causal pattern. This is the threshold used by the correlation filter itself, so a feature that the filter would have grouped with the causal variant also counts as a recovery. Variants removed by that filter are expanded before the ranking is read, each one inheriting the SHAP value and the rank of its cluster representative. This applies to the bac-nortia models and to pyseer and Kover, which were trained on the same filtered matrix; PhenotypeSeeker selects its own k-mers and has no such groups. For a model that recovered no loci, we report instead the highest absolute Pearson correlation reached by any of its top features. The chance baseline is the chance of loci recovering by random selection, the number is dependent on the number of features the model considers for prediction.

## Data and code availability

bac-nortia is available at https://github.com/microbial-pangenomes-lab/bac-nortia, as well as a package on the pypi package registry and bioconda. The curated datasets, their phenotypes used to train the models are available at https://github.com/microbial-pangenomes-lab/GWAS-benchmark, the assembed genomes have been uploaded at https://huggingface.co/datasets/microbial-pangenomes-lab/GWAS-benchmark. The set of initial curated datasets and the prompts used to expand and annotate the studies is available at https://github.com/microbial-pangenomes-lab/2026_literature_parsing.

## Author contributions

MG conceived the study; AM and MG wrote the bac-nortia code; MG collected the curated datasets; AM performed all the computational analyses and generated figures; MG and AM wrote the manuscript.

## Acknowledgments

A.M. and M.G. were supported by the Deutsche Forschungsgemeinschaft (DFG, German Research Foundation) under Germany’s Excellence Strategy – EXC 2155 (Project No. 390874280). The funders played no role in study design, data collection, analysis and interpretation of data, or the writing of this manuscript.

## Supplementary Materials

**Supplementary Table S1**. Overview of the 15 curated bacterial genomics datasets, target phenotypes, and experimentally or *in silico* validated causal variants used to benchmark bac-nortia.

**Supplementary Table S2**. Predictive performance metrics across training, validation, and test splits for all benchmarked models and input feature representations across all 59 phenotype targets.

**Supplementary Table S3**. Predictive performance metrics across training, validation, and test splits for all bac-nortia models comparing gene-cluster k-mers, reference SNPs and indels, and combined SNPs/indels plus gene presence/absence input representations.

