## Supplementary Figures for "Application of modern shallow-learning and tabular foundation models for the prediction of bacterial phenotypes"

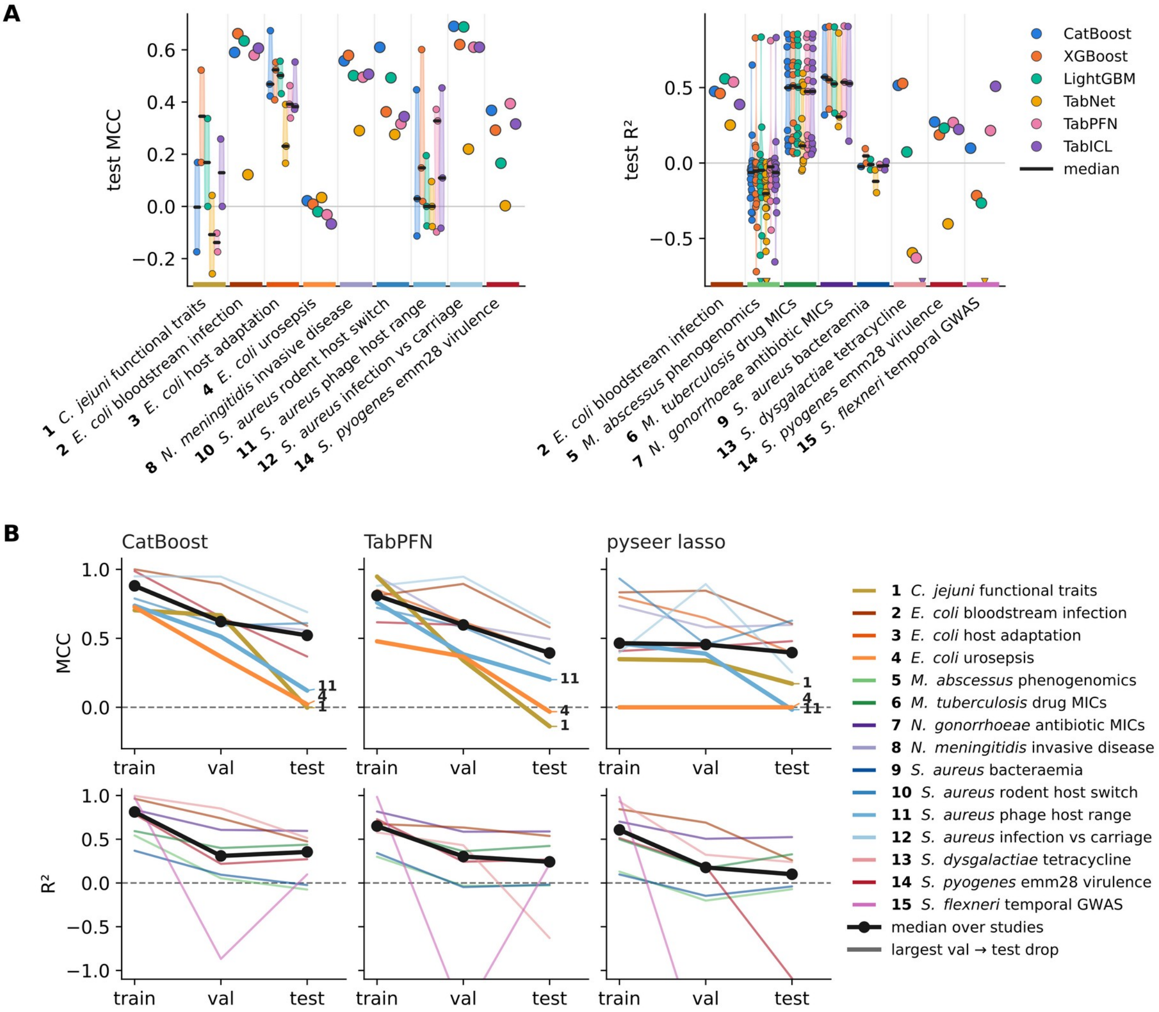


**Supplementary Figure 1. Prediction performance on the curated datasets.** A) Test set performance for the datasets with binary (left panel) and continuous (right panel) phenotypes across all bac-nortia models; each dot is a single target phenotype. B) Prediction performance on training (train), validation (val), and test sets across all binary (top panel) and continuous (bottom panel) phenotypes, in a representative model for gradient-boosted trees (Catboost), tabular foundation models (TabPFN) and ElasticNet (pyseer lasso). Each colored line represent the median performance for each study, the black solid line the median across all studies.

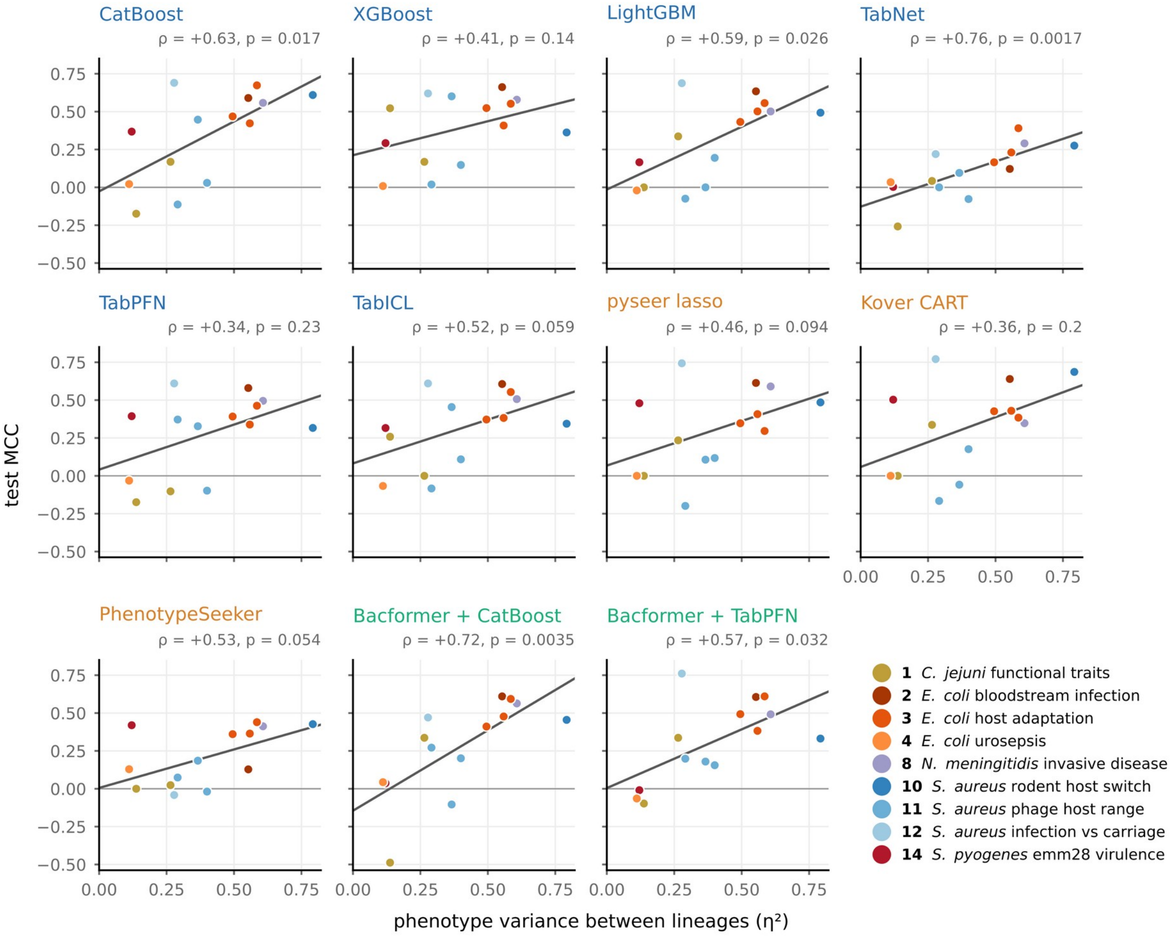


**Supplementary Figure 2. Prediction performance on the curated datasets.** Correlation between phenotype variance between lineages and Matthews correlation coefficient (MCC) on the test set for the datasets with binary phenotypes, across all tested models. Each dot is the mean of one dataset. The solid diagonal line indicates the linear regression fit.

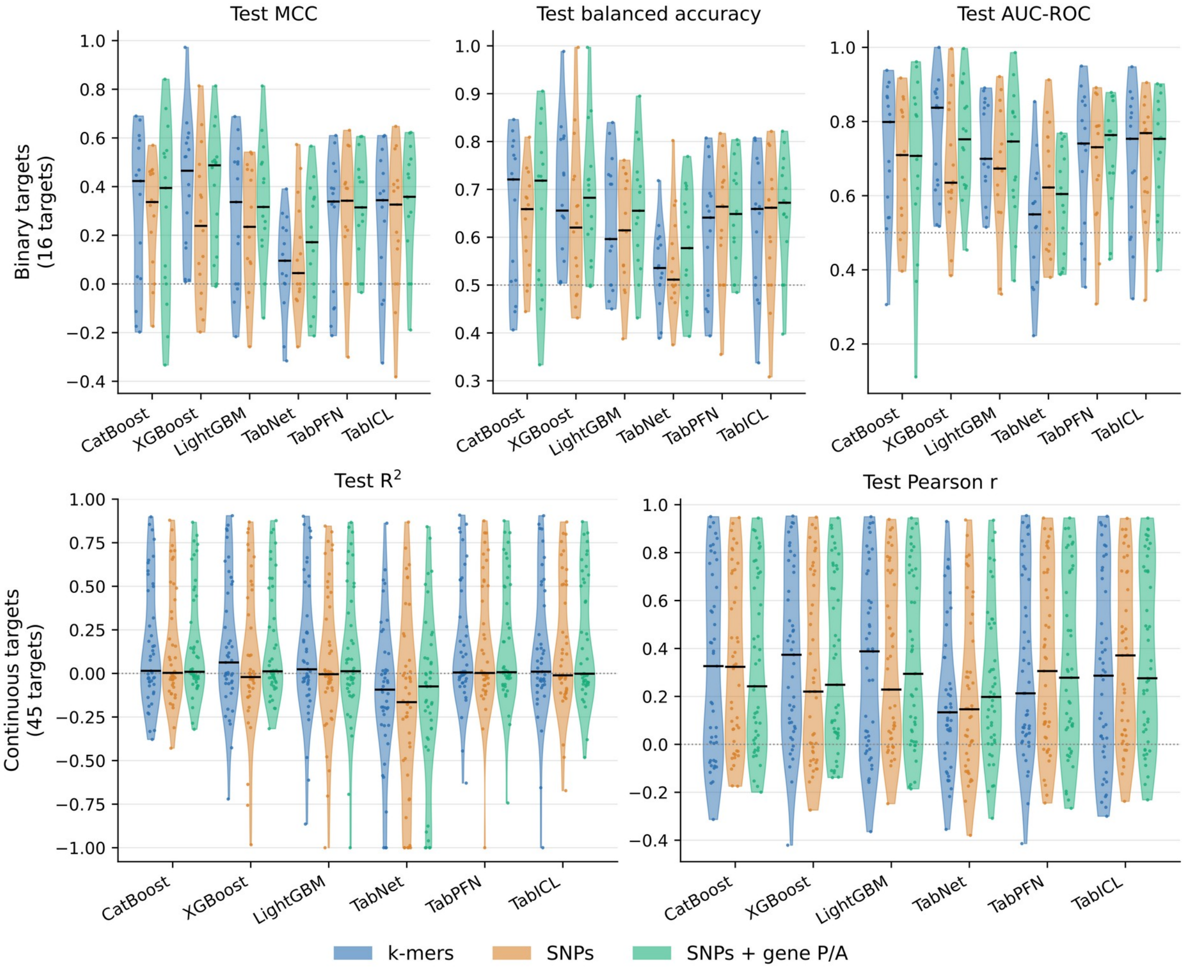


**Supplementary Figure 3. Test set prediction performance for the bac-nortia models across all binary (top panels) and continuous (bottom panels) phenotypes.** Each dot represents a phenotype in the curated dataset, each panel shows a different metric, and the black horizontal line indicates the median. P/A: presence/absence.

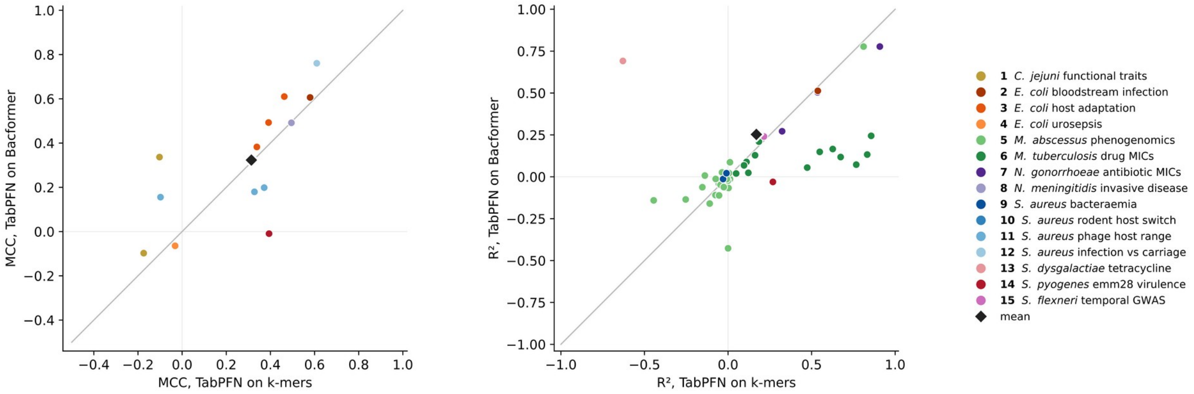


**Supplementary Figure 4. Test set prediction performance for TabPFN models trained on k-mer presence/absence patterns and contextual gene embeddings.**

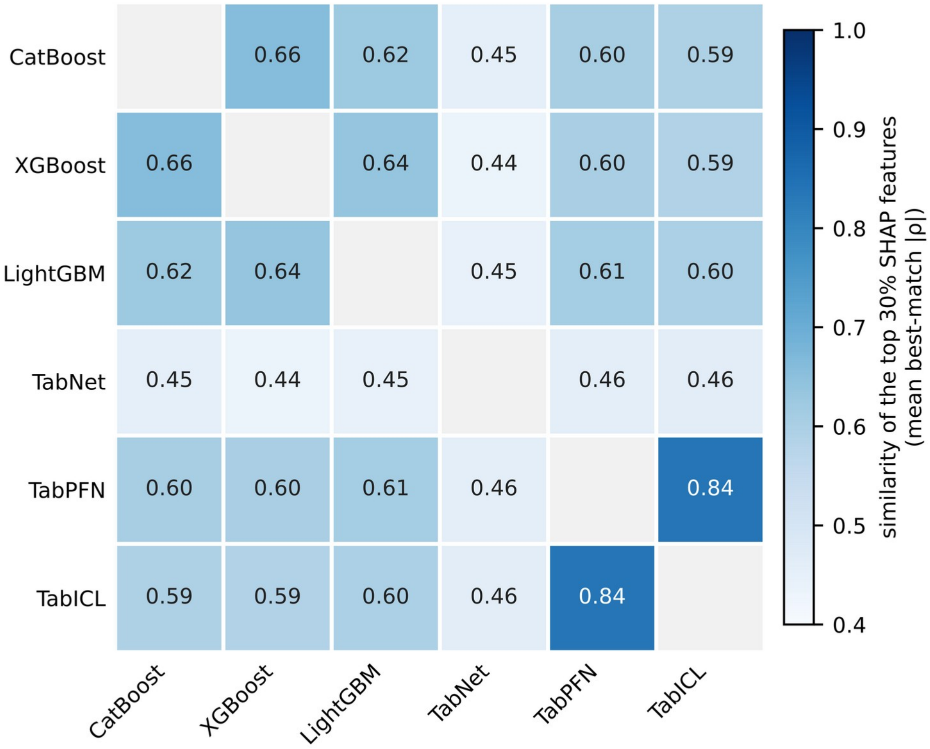


**Supplementary Figure 5. Correlation of matched features between pairs of bac-nortia models on the curated datasets.** Each square reports the average Spearman's correlation coefficient for the top 30% of features by absolute SHAP value. Each feature in one model is paired with its most correlated feature in the other model; the matching is then repeated in the opposite direction and the two values are averaged.

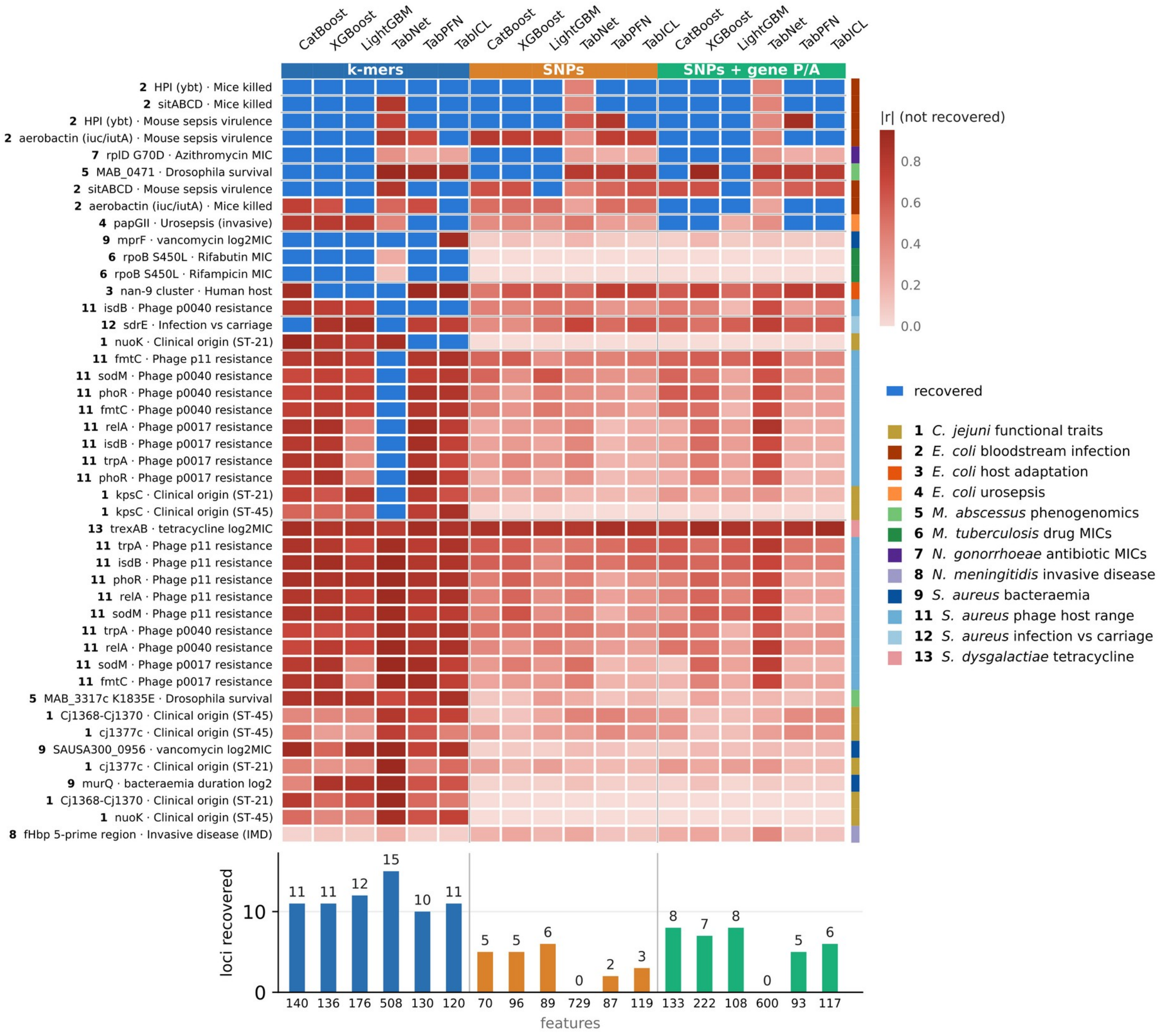


**Supplementary Figure 6. Recovery of causal variants across variant types, models, and studies.** Direct recovery of known variants (blue squares) and highest absolute Pearson correlation found for models/study pairs with no direct recovery (red squares), using three variant sets (top row). The palest red squares indicate an absolute Pearson correlation close to zero. The barplot at the bottom of the heatmap indicates the total number of loci recovered by each model and variant set.

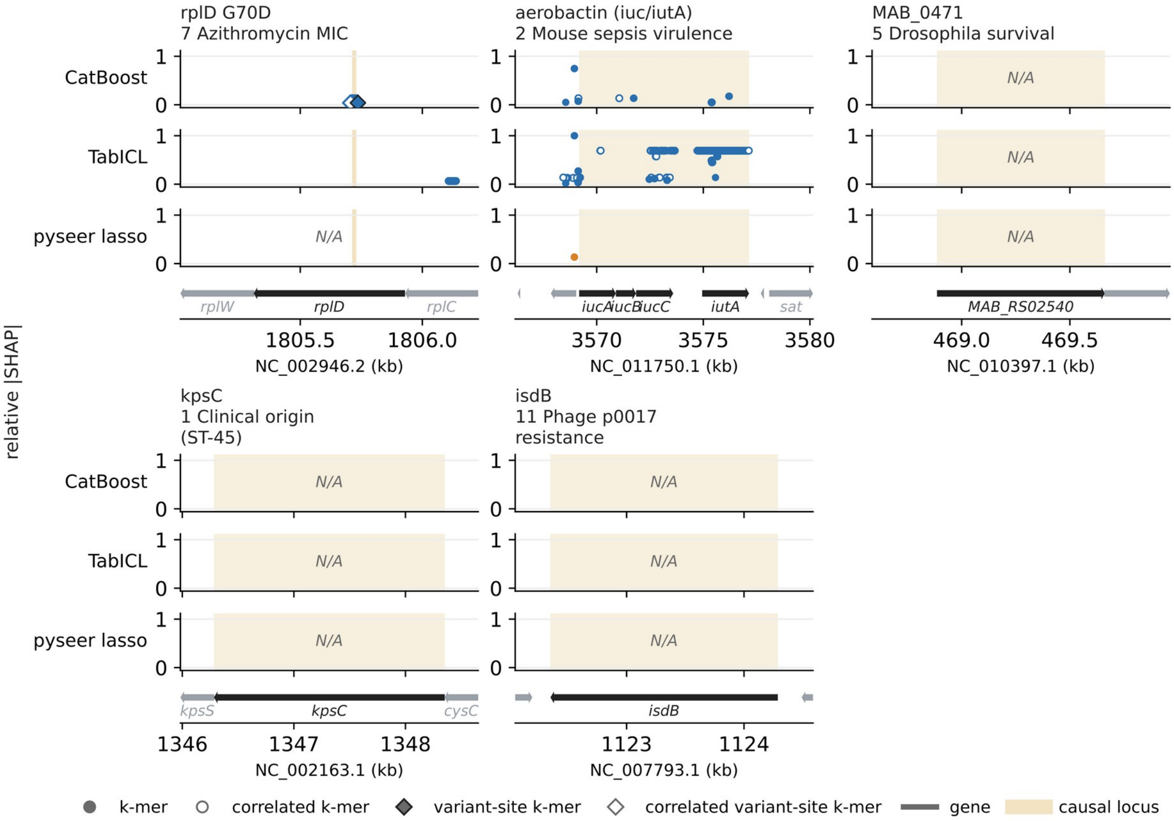


**Supplementary Figure 7. Additional visualizations of SHAP values against genomic coordinates.** Examples for five studies across three models. N/A indicates that no features with absolute SHAP value greater than zero were found in that region.
